# AI-Driven Drug Repurposing for Glioblastoma with Experimental Validation

**DOI:** 10.64898/2026.12.11.773251

**Authors:** David Wang, Gang Song, Tingying (Helen) Zeng

## Abstract

Glioblastoma multiforme (GBM) remains the most lethal primary brain malignancy in adults, with a median prognosis of 15 to 18 months. Drug repurposing offers a way for new therapeutics that would bypass the cost and timeframe of *de novo* development, but candidate prioritization remains a bottleneck. This study asked whether deep learning-based docking affinity predicts cellular efficacy well enough to serve as a first-pass screen for GBM drug candidates.

Differential expression analysis of TCGA-GBM against GTEx normal brain tissue identified 17,936 differentially expressed genes from 55,798 tested. Topoisomerase II alpha (TOP2A) was selected as the primary target on the basis of strong upregulation in tumor tissue and a significant association between high expression and reduced overall survival (log-rank p = 0.031). A library of 244 FDA-approved compounds was docked against TOP2A using Boltz-2 with AutoDock Vina as a corroborating method and filtered for predicted blood-brain barrier penetration using CNS Multiparameter Optimization scoring. The three highest-affinity compounds clearing the filter were amsacrine (-10.3 kcal/mol), teniposide (-9.7 kcal/mol), and doxorubicin (-8.9 kcal/mol).

All three compounds were tested against GL261 murine glioblastoma cells at 0.04, 0.2, and 1.0 µM over four days, quantified by two independent methods: automated cell counting at the Day 4 endpoint and daily phase-contrast imaging with AI-based segmentation. Every compound reduced viability in a dose- and time-dependent manner, reaching approximately 99% inhibition at 1.0 µM. At the two sub-saturating concentrations, experimental potency ranked amsacrine > teniposide > doxorubicin, matching the rank order of predicted binding affinity, with significant cross-compound differences at both 0.04 µM (F = 56.3, p = 1.3 × 10^−4^) and 0.2 µM (F = 11.1, p = 0.0096). The two quantification methods agreed on this order independently. Amsacrine, which has received little attention in the GBM repurposing literature relative to teniposide and doxorubicin, was the most potent compound tested.

These results support deep learning docking affinity as a useful prioritization signal for GBM drug repurposing and identify amsacrine as a candidate warranting evaluation in human glioblastoma cell lines and in vivo models.

## 1. Introduction

Glioblastoma multiforme is the most prevalent and lethal primary brain malignancy in adults, accounting for roughly 15% of all primary brain tumors. Standard care combines surgical resection, radiotherapy, and chemotherapy with temozolomide, yet median survival remains 15 to 18 months from diagnosis.

Three features of the disease account for this. The tumor grows diffusely and infiltratively, which makes complete surgical removal impossible. It resists conventional therapy through cancer stem cell populations capable of self-renewal and regrowth, and through upregulated DNA repair enzymes that counteract the genotoxic effects of temozolomide and radiation. Finally, the blood-brain barrier (BBB) excludes more than 98% of small-molecule drugs from the central nervous system (CNS), which eliminates most of the pharmacopoeia from consideration before efficacy is even at issue.

Drug repurposing identifies new therapeutic applications for compounds that are already approved or under investigation. Because safety profiles and manufacturing processes are established, repurposing compresses both the cost and the timeline of drug development. Combined with computational screening, it permits exploration of compound libraries at a scale that would be infeasible to test experimentally. The approach has been applied to glioblastoma specifically, with attention to agents that cross the blood-brain barrier and carry acceptable adverse effect profiles.

Molecular docking predicts the preferred binding orientation and affinity of a small molecule against a target protein. Binding affinity is reported in kilocalories per mole, with more negative values indicating stronger predicted interaction. This study used Boltz-2, a deep learning structure prediction and docking platform capable of GPU-accelerated screening, with AutoDock Vina as a corroborating method. Compounds were additionally scored using the CNS Multiparameter Optimization (CNS-MPO) algorithm, which estimates the likelihood of central nervous system penetration from physicochemical properties; a score above 4.0 indicates favorable predicted penetration.

Two gaps motivated this work. First, no published docking studies applying Boltz-2 to glioblastoma-relevant targets were identified, so the platform’s predictive value in this setting is untested. Second, and more fundamentally, computational screening pipelines are frequently reported without experimental confirmation that predicted affinity tracks cellular efficacy. A pipeline that ranks compounds well is useful; one that ranks them arbitrarily is not, and the difference can only be established by testing.

### 1.1 Hypothesis

It was hypothesized that small molecule inhibitors of genes significantly associated with glioblastoma mortality, identified through differential expression analysis of TCGA-GBM patient samples, would decrease glioblastoma cell viability.

Specifically, if topoisomerase II inhibitors with favorable predicted blood-brain barrier permeability (CNS-MPO > 4.0) and strong predicted binding affinity to TOP2A are applied to GL261 murine glioblastoma cells, then they will reduce cell viability in a dose- and time-dependent manner, and their rank order of experimental efficacy will mirror their rank order of predicted binding affinity, because stronger target binding should produce more effective inhibition and greater disruption of proliferation.

## 2. Materials and Methods

### 2.1 Bioinformatic Target Identification

RNA-sequencing data from The Cancer Genome Atlas (TCGA-GBM) and the Genotype-Tissue Expression project (GTEx, normal brain tissue) were obtained through the TCGAbiolinks R package. Raw counts were normalized and differential expression analysis was performed using DESeq2. Genes were considered significantly differentially expressed at thresholds of absolute Log2 fold change greater than 2 and Benjamini-Hochberg adjusted p-value below 0.05. Of 55,798 genes analyzed, 17,936 met these criteria.

Kaplan-Meier survival analysis was then performed on TCGA-GBM patient data, stratified by expression level of each candidate gene, to distinguish genes that are merely dysregulated from those associated with clinical outcome. TOP2A (topoisomerase II alpha) and DLGAP5 (discs large homolog associated protein 5), both involved in DNA replication and chromosome decatenation, showed strong upregulation in tumor tissue and a significant association between high expression and reduced overall survival (log-rank p = 0.031 and p = 0.05 respectively). TOP2A was selected as the primary therapeutic target.

### 2.2 Computational Screening and CNS-MPO Filtering

The three-dimensional crystal structure of TOP2A was obtained from the Protein Data Bank. Molecular docking was performed in Python using Boltz-2, a deep learning platform run with CUDA GPU acceleration, with AutoDock Vina as a corroborating method. A library of 244 FDA-approved small molecules was screened against the TOP2A binding site to predict binding affinities in kcal/mol.

All compounds were additionally scored using the CNS-MPO algorithm implemented via the RDKit cheminformatics library. Only compounds scoring above 4.0 were retained. The three highest-affinity compounds satisfying this filter were selected for experimental validation: amsacrine (-10.3 kcal/mol), teniposide (-9.7 kcal/mol), and doxorubicin (-8.9 kcal/mol), all known topoisomerase II inhibitors.

### 2.3 Cell Culture

GL261 murine glioblastoma cells (Millipore-Sigma) were thawed and initiated in culture. Cells were maintained in a 75 cm^2^ flask in DMEM complete medium (Sigma), supplemented with 10% fetal bovine serum and 1% penicillin-streptomycin, at 37 °C with 5% CO_2_. On 2nd day, cells were passaged at approximately 20% confluency into seven flasks to expand the culture. On day 8, two flasks were passaged at a 1:10 ratio to generate suspensions for experimental seeding.

### 2.4 Pilot Experiment

A pilot experiment beginning on day 6 established technical procedures and bracketed the working concentration range. Cells were counted using a Countess II automated cell counter with trypan blue exclusion; three measurements averaged 6.84 × 10^6^ cells/mL at 94% viability. Cells were seeded at 250,000 cells per well in 6-well plates. Four concentrations per drug were prepared from a 10 mM DMSO stock by serial dilution, corresponding to 1, 3, 15, and 75 µL of stock in 3 mL of medium. All four concentrations proved lethal across every condition, so pilot data were excluded from analysis. The pilot established that the working range required reduction by approximately two orders of magnitude.

### 2.5 Cell Seeding

The primary experiment began on day 8. GL261 cells were seeded at 250,000 cells per well in 6-well plates containing 3 mL of DMEM complete medium. A separate plate of DMSO vehicle control wells was prepared at the same time from the same suspension. Cells were allowed to adhere for 24 hours before treatment.

### 2.6 Drug Dilution and Treatment

Each compound was dissolved in DMSO at a stock concentration of 10 mM. On Day 1), stocks were diluted to a 1 mM working solution by combining 10 µL of stock with 90 µL of DMSO. Three treatment concentrations were prepared from this working solution:

- 1.0 µM: 3 µL of 1 mM solution added directly to 3 mL of medium per well.
- 0.2 µM: 10 µL of 1 mM solution plus 40 µL DMSO to give a 200 µM intermediate; 3 µL of intermediate added to 3 mL of medium.
- 0.04 µM: 10 µL of 200 µM intermediate plus 40 µL DMSO to give a 40 µM intermediate; 3 µL of intermediate added to 3 mL of medium.

Each concentration was applied in triplicate for each compound. DMSO vehicle controls (3 µL DMSO in 3 mL of medium) were run in triplicate, matching the maximum solvent volume delivered to any treated well.

### 2.7 Daily Imaging

Beginning on Day 0, phase-contrast images were captured daily through Day 4 for every well across all replicates, concentrations, and compounds, using a 20x objective. These images provided the source data for time-resolved quantification.

### 2.8 Day 4 Endpoint Counting

On Day 4 the experiment was terminated. For each well, floating and dead cells were removed by aspiration. Wells were washed with 1X D-PBS, then treated with 1 mL of 1X Trypsin-EDTA and incubated at 37 °C for approximately five minutes until cells detached and rounded. Cells were resuspended in 1 mL of DMEM and combined with the 1 mL trypsin wash for a final volume of approximately 3 mL per well. Live cell concentrations were measured using the Countess II with trypan blue exclusion, with three readings taken per well.

### 2.9 Image Analysis

Daily images from Days 0 through 4 were analyzed using CellPose, a generalist deep learning platform for cellular segmentation. Automated counts were verified against manual counts on a subset of images before the method was applied to the full dataset. Counts are reported as objects per 20x field, with three fields per condition per day, expressed as a percentage of the same-day DMSO control.

Cell counts per field are reported directly rather than converted to volumetric density. An initial analysis derived a per-condition conversion factor from each condition’s own Day 4 endpoint measurement and applied it across all five days.

### 2.10 Statistical Analysis

Inhibition data were analyzed by one-way analysis of variance with Tukey’s Honest Significant Difference post-hoc test at a significance level of 0.05, implemented in Python. Percent inhibition was calculated as the difference between the DMSO control mean and the treated mean, divided by the DMSO control mean. Endpoint and imaging data were analyzed separately rather than pooled, since they measure different quantities. Figures were generated in Python and Excel.

### 2.11 Materials

| **Category** | **Items** |
|---|---|
| Cell line | GL261 murine glioblastoma cells (Millipore-Sigma) |
| Media | DMEM complete (Sigma), 10% fetal bovine serum, 1% penicillin-streptomycin |
| Reagents | DMSO, 1X D-PBS, 1X Trypsin-EDTA, trypan blue |
| Plasticware | 75 cm<sup>2</sup> tissue culture flasks, 6-well plates (Millipore-Sigma) |
| Test compounds | Amsacrine, teniposide, doxorubicin (MedChemExpress; 10 mM DMSO stocks) |
| Equipment | CO<sub>2</sub> incubator (37 C, 5% CO<sub>2</sub>), Countess II automated cell counter, phase-contrast microscope (20x, 40x) |
| Software | R (TCGAbiolinks, DESeq2, survival); Python (Boltz-2, AutoDock Vina, RDKit); CellPose; Excel |

## 3. Results

### 3.1 Target Identification

Differential expression analysis of TCGA-GBM against GTEx normal brain tissue identified 17,936 differentially expressed genes from 55,798 tested, using thresholds of absolute Log2 fold change above 2 and adjusted p-value below 0.05. Figure 1 presents the volcano plot of all genes analyzed.

**Figure 1.**
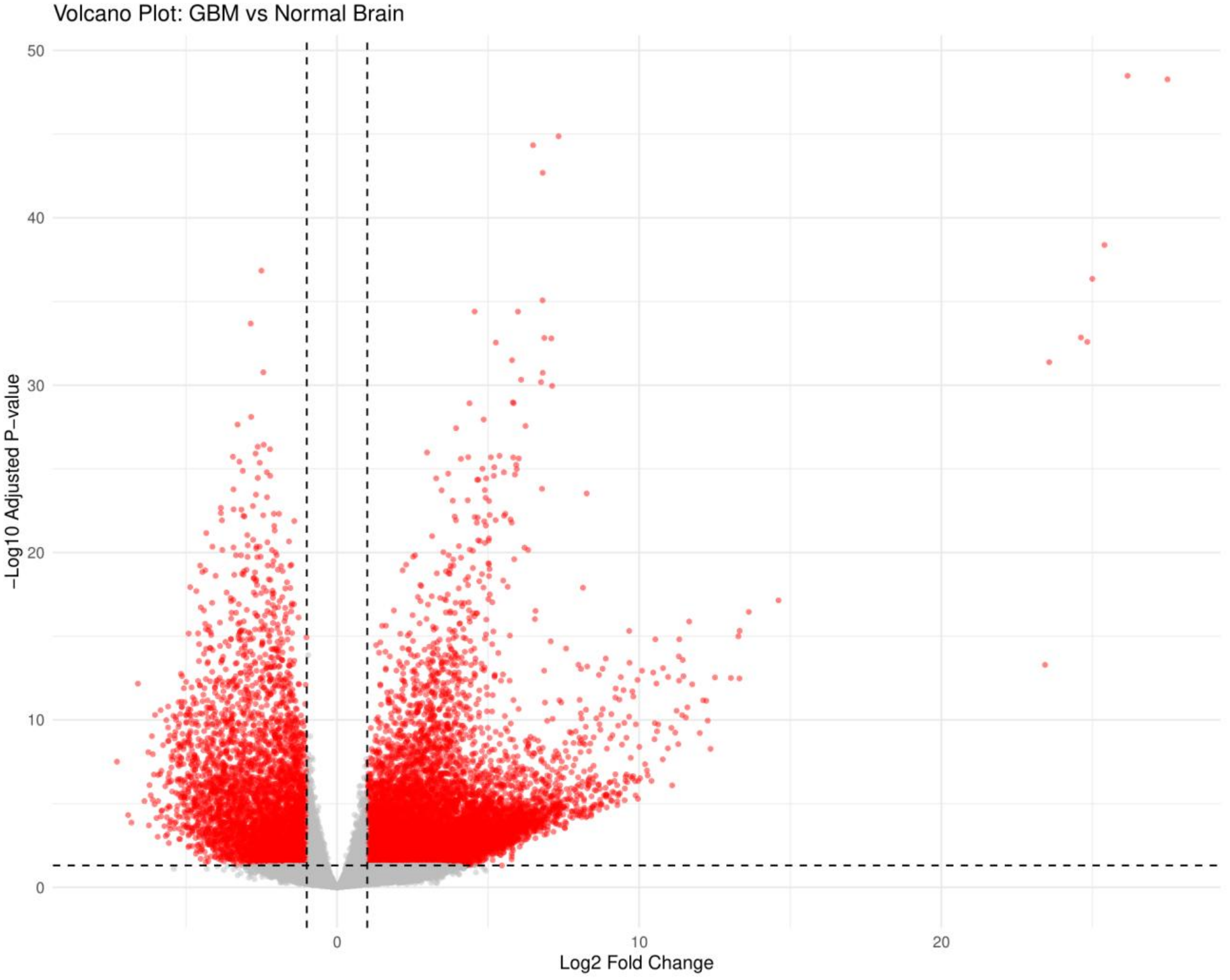
Volcano plot of differential expression, TCGA-GBM versus GTEx normal brain. Points above the significance and fold-change thresholds are highlighted; TOP2A and DLGAP5 are labeled.

**Figure 2.**
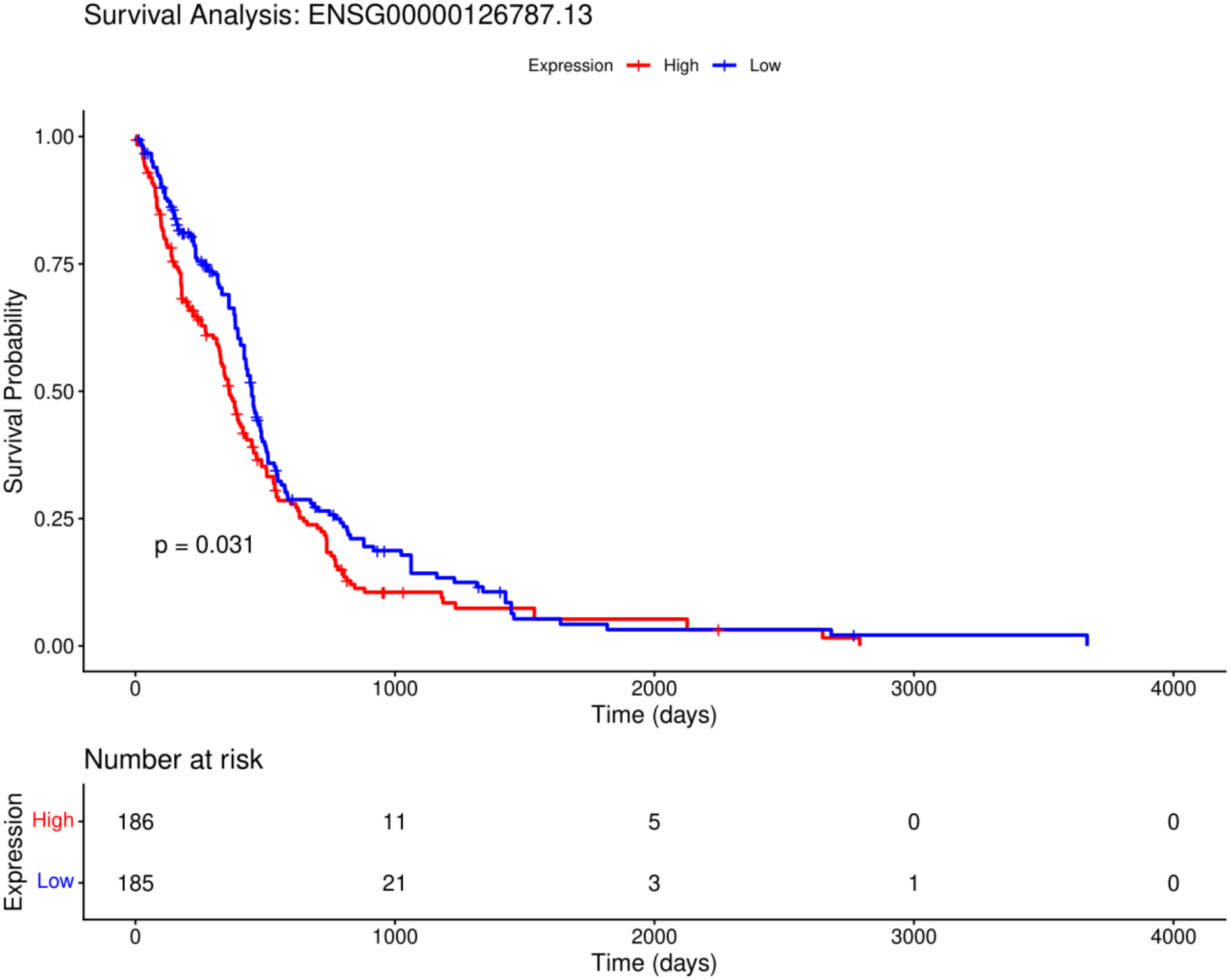
Kaplan-Meier overall survival curves for TCGA-GBM patients stratified by TOP2A expression. High expression is associated with reduced survival (log-rank p = 0.031).

Differential expression alone identifies genes that distinguish tumors from normal tissue, but not genes whose expression bears on patient outcome. Kaplan-Meier analysis was therefore applied to each candidate. TOP2A and DLGAP5 both showed strong upregulation and a significant association between high expression and reduced overall survival. TOP2A was selected as the primary target on the strength of this dual evidence and its established role in DNA replication.

### 3.2 Computational Drug Selection

Docking of 244 FDA-approved compounds against the TOP2A binding site, followed by CNS-MPO filtering at a threshold of 4.0, identified three topoisomerase II inhibitors as top candidates. Amsacrine showed the strongest predicted binding, followed by teniposide and doxorubicin (see Table 2). All three cleared the CNS-MPO threshold, indicating physicochemical properties compatible with predicted blood-brain barrier penetration.

**Table 1.** Selected differentially expressed genes in GBM. Adjusted p-values are from DESeq2 differential expression testing; log-rank p-values are from Kaplan-Meier survival analysis of TCGA-GBM patients stratified by expression level. These are distinct tests and are reported separately.

| **Gene** | **Log2FC** | **DESeq2 adj. p** | **KM log-rank p** | **Function** |
|---|---|---|---|---|
| TOP2A | 7.094 | < 0.05 | 0.031 | DNA replication and decatenation; topoisomerase II alpha |
| DLGAP5 | 7.332 | < 0.05 | 0.050 | Microtubule-associated; discs large homolog associated protein 5 |

**Table 2.** Molecular docking results and CNS-MPO scores for the three selected compounds.

| **Compound** | **Target** | **Binding affinity (kcal/mol)** | **CNS-MPO score** |
|---|---|---|---|
| Amsacrine | TOP2A | -10.3 | > 4.0 |
| Teniposide | TOP2A | -9.7 | > 4.0 |
| Doxorubicin | TOP2A | -8.9 | > 4.0 |

### 3.3 Time-Resolved Imaging

Daily imaging provides an independent measure of the same wells. Figure 3 shows phase-contrast images of GL261 cultures treated with 0.2 µM amsacrine at Days 1, 3, and 4, demonstrating progressive reduction in cell density with drugs. The Control cultures grew approximately 40% over the four-day period, from 302 to 422 objects per field, confirming that the vehicle did not itself impair proliferation.

**Figure 3.**
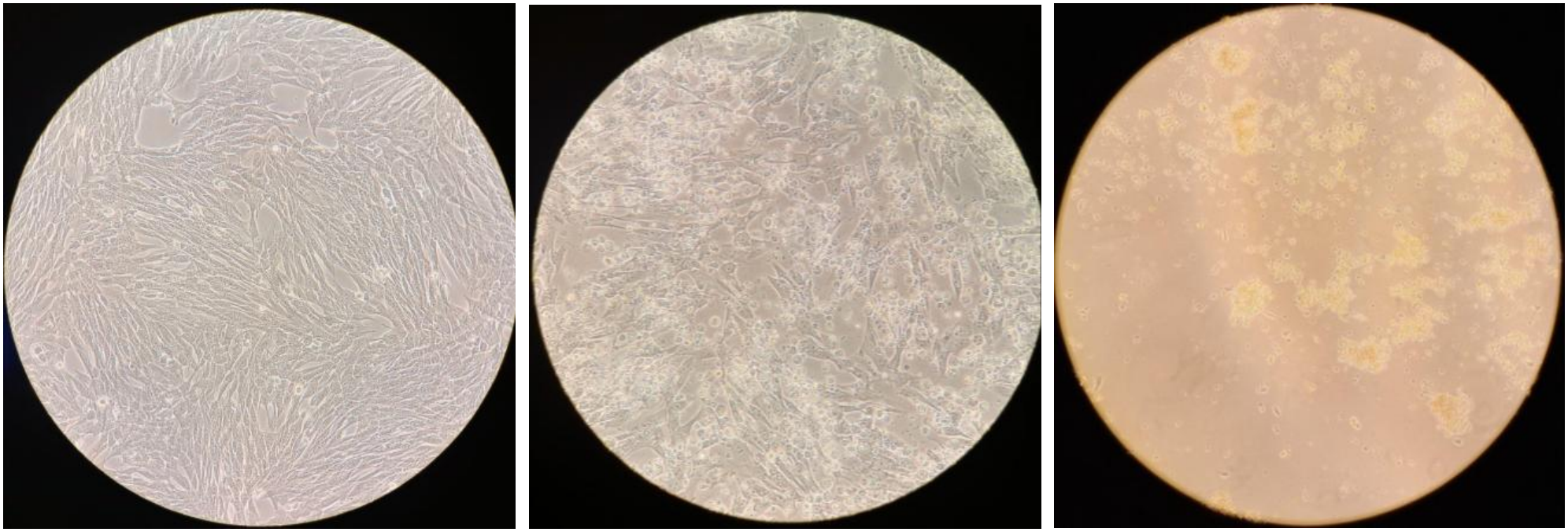
Representative phase-contrast images of GL261 cultures treated with 0.2 µM amsacrine at Days 1, 3, and 4 from left to right, showing progressive reduction in cell density.

### 3.4 Endpoint Viability at Day 4

All three compounds reduced GL261 viability at every concentration tested. Table 3 reports the measured cell density against the DMSO control‥

**Table 3.** Live cell concentrations (cells/mL) measured by Countess II with trypan blue exclusion at Day 4, three readings per condition. Each well contained approximately 3 mL final volume.

| **Compound** | **0.04 µM** | **0.2 µM** | **1.0 µM** |
|---|---|---|---|
| Amsacrine | 169,000 / 199,000 / 152,000 | 23,500 / 70,400 / 11,700 | 17,600 / 17,600 / 11,700 |
| Teniposide | 604,000 / 557,000 / 422,000 | 416,000 / 516,000 / 375,000 | 5,860 / 17,600 / 23,500 |
| Doxorubicin | 780,000 / 786,000 / 938,000 | 733,000 / 346,000 / 399,000 | 5,860 / 17,600 / 11,700 |
| DMSO control | 1,690,000 / 2,760,000 / 2,420,000 | — | — |

Figure 4 shows the cell density over time for three varying concentrations of each drug candidate, which clearly showed the time-dependent decrease in cell density over the 4 days period.

**Figure 4:**
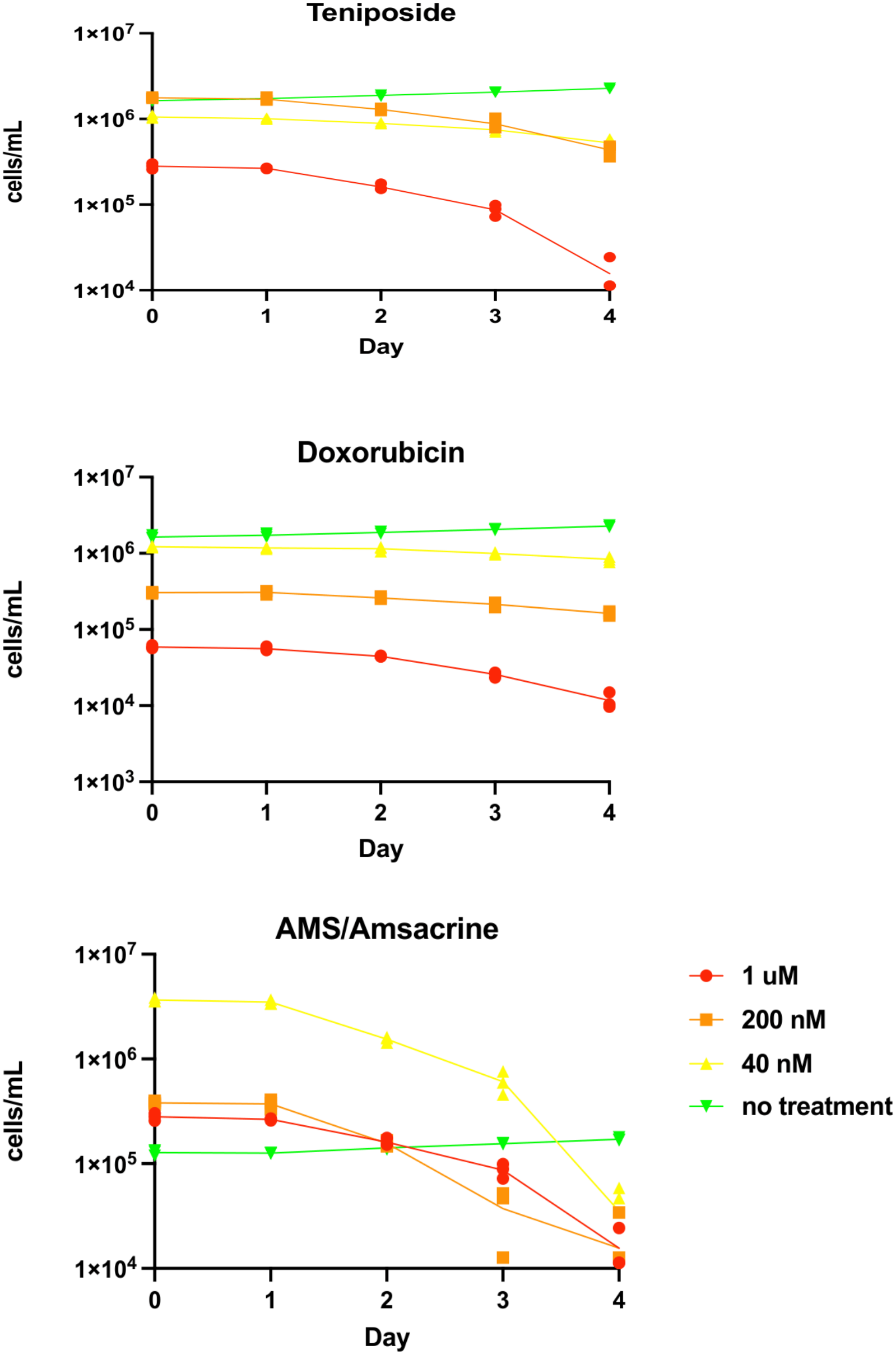
*Cell density over time across three varying concentrations of 3 drug candidates (Top is for* teniposide, middle is for doxorubicin, and bottom is for amsacrine).

Table 4 shows the corresponding percent of inhibition for each drug candidate, and Figure 5 compares the percentage of cell inhibition across concentrations for all three compounds at day 4. The rank order of inhibition at the two sub-saturating concentrations was amsacrine, then teniposide followed by doxorubicin, matching the rank order of predicted binding affinity (see Table 2). Cross-compound differences were significant at 0.04 µM (F = 56.3, p = 1.3 × 10^−4^) and at 0.2 µM (F = 11.1, p = 0.0096). At 1.0 µM all three compounds converged on approximately 99% inhibition and were statistically indistinguishable (F = 0.36, p = 0.71), consistent with saturation.

**Figure 5.**
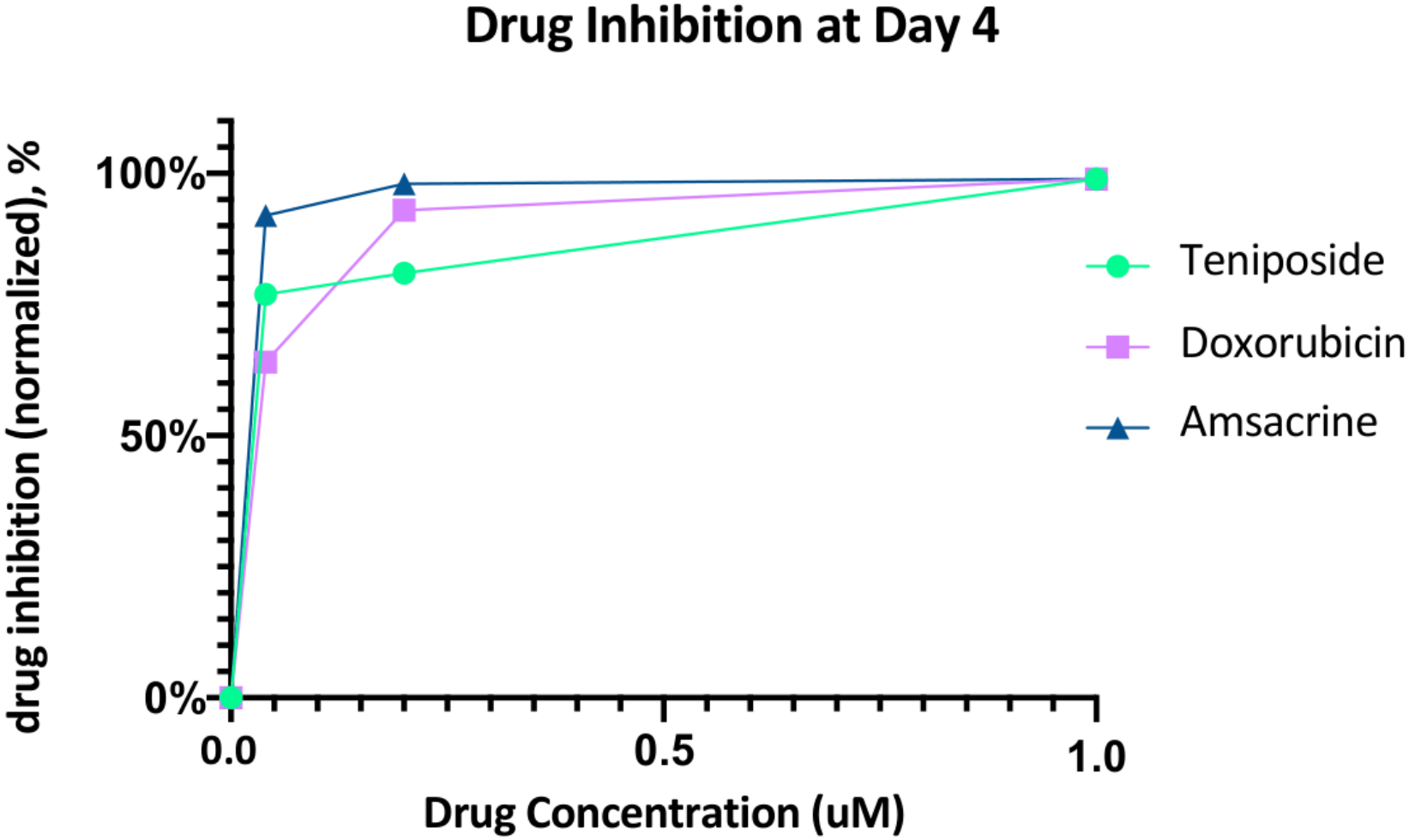
Percentage of cell inhibition across concentrations for all three compounds at day 4.

**Table 4.** Percent inhibition of GL261 viability at Day 4, calculated against a DMSO control mean of 2.29 × 10^6^ cells/mL.

| **Compound** | **0.04 µM** | **0.2 µM** | **1.0 µM** |
|---|---|---|---|
| Amsacrine | 92.4% | 98.5% | 99.3% |
| Teniposide | 77.0% | 81.0% | 99.3% |
| Doxorubicin | 63.6% | 78.5% | 99.5% |

## 4. Discussion

The central question was whether predicted binding affinity carries information about cellular efficacy. It does, within this drug-target combination and concentration range. At both sub-saturating concentrations the experimental rank order reproduced the docking rank order, and it did so under two quantification methods that share no instrumentation, no operator step beyond the shared culture. The endpoint measurement counts live cells after dissociation; the imaging measurement counts adherent objects in situ.

The convergence at 1.0 µM is equally informative. All three compounds reached approximately 99% inhibition and became statistically indistinguishable by endpoint counting. A screen conducted only at that concentration would have concluded that the three compounds are equipotent and would have discarded the affinity signal entirely. Discrimination between candidates is available only below saturation, which has a practical implication for how such screening study should be designed.

The two methods diverge in magnitude at 1.0 µM, where endpoint counting reports higher inhibition than imaging does. This has a straightforward explanation in the protocol. Dead and floating cells were aspirated before dissociation, so the endpoint measurement counts only cells that remained adherent and viable, while phase-contrast imaging still captures rounded and dying cells within the field. The two measures should diverge most where killing is heaviest, and they do.

Amsacrine was the most potent compound tested at both discriminating concentrations. This is worth noting because the glioblastoma repurposing literature on topoisomerase II inhibition has concentrated on etoposide and doxorubicin. Amsacrine is an approved acridine derivative with an established clinical safety profile, and its performance here, combined with a CNS-MPO score above the penetration threshold, makes it a reasonable candidate for further evaluation.

Some care is warranted in stating what the affinity-efficacy correlation establishes. Three compounds sharing a mechanism, ranked at two concentrations, is a narrow test. The result is consistent with docking affinity predicting potency, but it is also consistent with any property that happens to co-vary with affinity across these three molecules. Distinguishing these possibilities requires a larger and more mechanistically diverse compound set, and full concentration-response curves rather than discrete points. What the present data support is the more limited claim that the pipeline prioritized correctly here, which is the claim relevant to using it as a first-pass filter.

## 5. Limitations and Future Directions

GL261 is a murine glioblastoma line. It is well characterized and syngeneic to C57BL/6 mice, which makes it suitable for eventual immunocompetent in vivo work, but confirmation in human lines such as U87 or U251 is required before any clinical inference is drawn.

Cytotoxicity observed here cannot be attributed to TOP2A inhibition specifically. Topoisomerase II inhibitors have documented off-target effects, and no knockdown or rescue experiment was performed to establish target engagement. TOP2A is expressed at high levels in dividing tumor cells relative to largely post-mitotic normal brain tissue, which suggests some inherent selectivity, but this is an argument from expression pattern rather than a demonstration. Direct confirmation would require siRNA knockdown of TOP2A with assessment of whether drug sensitivity shifts accordingly.

Only three concentrations were tested, which is sufficient to establish dose dependence and rank order but not to determine IC50 values. Full concentration-response curves using a metabolic viability assay such as MTS or resazurin would permit quantitative potency comparison, would remove the ambiguity inherent in comparing two counting methods, and would characterize the shape of each compound’s response rather than sampling three points from it.

The three replicates per condition are technical rather than biological. They derive from a single seeding of a single passage, so they capture measurement and well-to-well variation but not independent biological variation. Replication across separate passages would strengthen the result.

CNS-MPO is a predictive score computed from physicochemical properties, not an empirical measurement. It indicates that a compound’s properties are compatible with central nervous system penetration; it does not establish that penetration occurs. In vivo pharmacokinetic work would be required to confirm brain exposure for any of these compounds.

## 6. Conclusions

- TOP2A was identified as a clinically relevant glioblastoma target through integrated differential expression analysis and Kaplan-Meier survival confirmation (log-rank p = 0.031), establishing both genomic and prognostic justification.
- Computational screening of 244 FDA-approved compounds using Boltz-2 and AutoDock Vina, filtered by CNS-MPO above 4.0, prioritized three topoisomerase II inhibitors: amsacrine (-10.3 kcal/mol), teniposide (-9.7 kcal/mol), and doxorubicin (-8.9 kcal/mol).
- All three compounds significantly reduced GL261 viability in a dose- and time-dependent manner, reaching approximately 99% inhibition at 1.0 µM (p < 0.05 against DMSO control for every condition).
- At both sub-saturating concentrations, experimental potency ranked amsacrine above teniposide above doxorubicin, matching the rank order of predicted binding affinity. Two independent quantification methods agreed on this ordering. At 1.0 µM the compounds were indistinguishable, indicating that discrimination requires sub-saturating conditions.
- Amsacrine was the most potent compound tested and is comparatively underexplored in the glioblastoma repurposing literature, making it a candidate for evaluation in human cell lines and in vivo models.

These findings support deep learning docking affinity as a useful prioritization signal for glioblastoma drug repurposing, subject to confirmation across a broader compound set and with full concentration-response characterization.

## 7. Acknowledgement

The first author D.W. is grateful to the Intern Research Opportunity at InnoBridge Institute. This project is supported by the Scholarship for the Future Scholars at IBI (www.innobridgeist.org).

